# A glue-on GPS tagging protocol for coypu (*Myocastor coypus*): insights from a pilot study

**DOI:** 10.64898/2026.12.02.770549

**Authors:** Olivier Gimenez, Camille Mottier, Camille Giacomel, Julie Blanchet, Samuel Perret, Annick Lucas, Christophe de Franceschi, Nathalie Vazzoler, Max Lecouturier, Romain Duda, Karine Berthier, Tanguy Le Brun, Nicolas Lescureux, Frank Rosell, Christian A. Robstad, Emmanuelle Artige, Sylvain Piry, Marco Cianchetti-Benedetti, Nathalie Charbonnel

## Abstract

Understanding the spatial ecology of invasive species is essential for effective management, particularly when ecological damage and sanitary risks are involved. GPS tracking offers valuable insights but remains challenging for semi-aquatic rodents. Here, we describe an exploratory glue-on GPS tagging protocol for coypu (*Myocastor coypus*), applied without anaesthesia and adapted from techniques used on Eurasian beavers (*Castor fiber*). The method avoids chemical immobilisation and collar-related entanglement risks, although potential post-release behavioural and welfare effects were not formally assessed. We tested this approach on 15 individuals, with variable outcomes, allowing us to assess both feasibility and constraints. While successful deployments yielded usable movement data, tag loss and performance issues were observed, likely related to species-specific behaviour such as burrow use and frequent immersion in water. We provide a detailed description of the protocol, field performance, and discuss limitations and recommendations for future applications. We do not draw ecological inference, but share practical methodological insights to inform future GPS studies on coypu and similar species.

## Introduction

GPS telemetry has become a cornerstone of wildlife research, providing detailed information on animal movements, home range, and habitat use (Cagnacci et al. 2010, Kays et al. 2015, Nathan et al. 2022). However, deploying GPS devices on free-ranging animals remains challenging in some species because of constraints related to animal body size, species behaviour, device attachment and ethical considerations associated with capture and handling (Latham et al. 2015, Hofman et al. 2019, Mortensen & Rosell 2020, Holton et al. 2021).

A key challenge is how telemetry devices are attached to animals. Adhesive-based attachment methods have been used across a wide range of mammalian taxa, including bats (O’Mara et al. 2014, Oleksy et al. 2015, Conenna et al. 2019), aquatic and marine mammals (e.g. Oksanen et al. 2015), marsupials (Cornelsen et al. 2022), and several rodent species, including fossorial and hibernating rodents (Morrant et al. 2022, Vasilieva et al. 2023, 2026, Lupyrev et al. 2026). Experience from these studies indicates that the effectiveness and safety of adhesive attachments depend strongly on the adhesive used and on species-specific characteristics such as body size, fur properties, grooming behaviour, habitat use and exposure to water or abrasive substrates (e.g. Carter et al. 2009).

Coypu (*Myocastor coypus*) are widely distributed invasive rodents in Europe and cause substantial ecological damage through grazing and burrowing (Carter & Leonard 2002, Bonnet et al. 2023) . They are also associated with sanitary risks, notably leptospirosis (Vein et al. 2014). Tracking coypu presents several specific challenges: they are semi-aquatic, frequently use narrow burrows, and their body shape and behaviour can complicate the use and retention of externally attached devices. Despite their importance for lethal control and other management interventions, fine-scale movement data for coypu remain scarce, likely reflecting these methodological challenges (see however Haramis & White 2011, Banjade et al. 2023).

Existing telemetry approaches involve important trade-offs in this species. Collar-mounted GPS devices have been used successfully in coypu, but Haramis & White (2011) reported foot entanglement and associated injury despite substantial effort to refine collar design. Conventional radio telemetry avoids some of the constraints associated with GPS units but requires repeated field relocations and provides much lower spatial and temporal resolution (Banjade et al. 2023).

Surgical implantation offers another possible attachment strategy, but requires a more invasive procedure, generally involving anaesthesia, greater handling and specialised expertise. These constraints are particularly relevant when rapid deployment on free-ranging animals is required. Adhesive attachment therefore provides an attractive complementary approach because devices can potentially be deployed rapidly without collars, surgery or chemical immobilisation. Glue-on techniques have already proved effective in other semi-aquatic rodents, particularly Eurasian and North American beavers (Robstad et al. 2021, Pitman & Bastille-Rousseau 2023) and European otters (Rosell et al. 2026), but have, to our knowledge, not previously been described for coypu. Coypu nevertheless present several characteristics that may make adhesive attachment particularly challenging, including frequent immersion and the use of narrow bank burrows where attached devices may be subjected to substantial abrasion.

Here, we describe a glue-on GPS tagging protocol for coypu applied without anaesthesia. We detail the method, report field performance, and discuss species-specific constraints that influence its success. Our objective is to provide practical guidance for future applications rather than to draw ecological inference.

## Methods

### Species

Coypu are semi-aquatic rodents closely associated with rivers, marshes and other wetlands. They spend much of their activity period swimming, feeding and grooming near water and frequently shelter in burrows excavated into riverbanks. Movements are generally concentrated along watercourses, although home-range size varies with sex, season and local environmental conditions, with males generally ranging more widely than females (Doncaster & Micol 1989, Banjade et al. 2023). These ecological characteristics create several challenges for externally attached telemetry devices, including repeated immersion, grooming and abrasion against burrow walls.

### Study context

The protocol was developed within an interdisciplinary project investigating interactions between coypu and humans in urban and peri-urban environments in southern France (Montpellier metropolitan area). The study was conducted in the Hérault department and focused on two hydrological systems: the Lez River and the Étang de l’Or pond and river system. Coypu are present throughout both systems, with regular opportunistic observations reported along the river courses and associated habitats (> 3900 occurrences over the 2006-2026 period; GBIF.org 29 April 2026).

### Capture and handling

Capture operations were conducted in the municipalities of Lattes and Prades-le-Lez by certified trappers registered with their respective local authorities, as required by regulation.

Between October 2025 and March 2026, coypus were captured using double-entry cage traps (henon.shop, Verton, France; “boîte à fauve” model; 100 × 30 × 30 cm) baited with apples. Traps were set in the late afternoon, activated overnight, and checked in the morning by the trappers. When an individual with sufficient body mass was captured, with the combined tag and adhesive mass remaining within the recommended 3-5% of body mass (Kenward 2001), the research team was notified and arrived on site within approximately one hour. Depending on the time at which an animal entered the cage, it could remain in the trap for approximately 1 to 13 hours.

Animals were handled, without the use of anaesthesia, and released at the capture site after approximately 20-40 minutes (Figure 1a). To minimize stress and facilitate handling, individuals were transferred from the trap into a dark burlap sack, limiting visual stimulation (Figure 1b). One operator restrained the animal within the sack, positioning its head towards a closed corner at the bottom of the sack, while a second operator exposed the tail and lower back to allow tag attachment.

**Figure 1.**
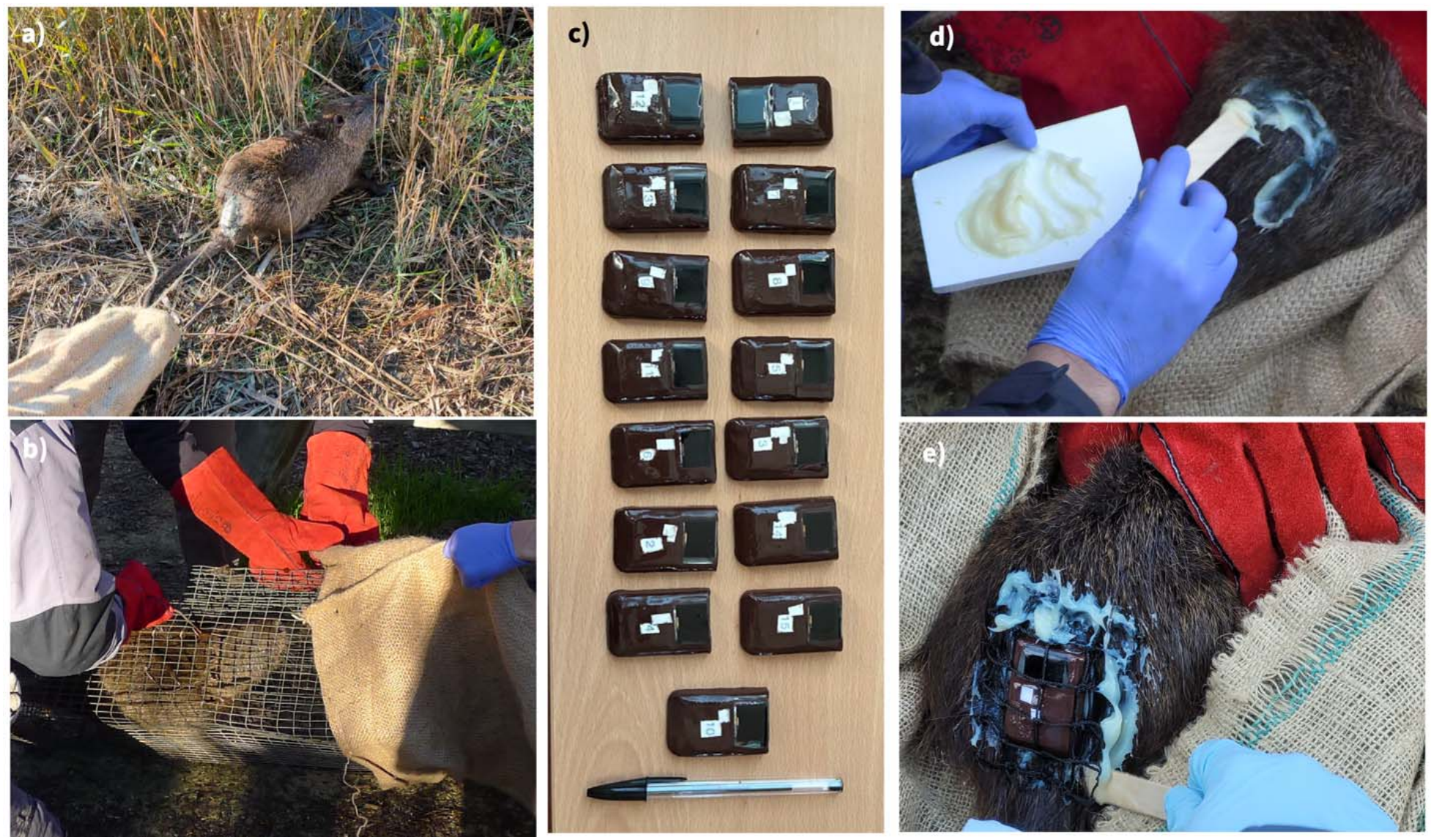
Field protocol for capturing, handling, and equipping coypus (*Myocastor coypus*) with GPS tracking devices in southern France. **(a)** Release of the individual at the capture site following handling; the white unit shown was used during a preliminary trial and differs only in color from the devices used in this study, as shown in (c). **(b)** Capture and handling of an individual using a cage trap. Animals were transferred into a dark burlap sack to reduce stress and safely restrained by trained operators. **(c)** GPS units prepared prior to deployment. **(d)** Preparation of the dorsal area and application of a two-component methacrylate adhesive to the guard hairs on the lower back, ensuring no contact with the skin. **(e)** Attachment of the GPS device, secured using the protective mesh and adhesive applied to the fur.

All personnel involved in handling and tag deployment had received the required training and authorization for handling live wild animals under French regulations. Protective equipment was systematically used to mitigate sanitary risks, particularly those associated with leptospirosis, and to prevent injuries. This included masks, boots, and thick protective gloves.

For each individual, a unique identifier was assigned and standard metadata were recorded, including the geographical coordinates of the capture site, time, weather conditions, and the identity of the personnel involved in handling and tag deployment.

Sex (determined by examination of the genital organs), body mass (kg), tail length and total length measured from tip of nose to end of tail, were recorded. Reproductive status was not systematically assessed; therefore, some females may have been pregnant or lactating at the time of capture. Age was not assessed, and individuals were selected based on body mass rather than age or developmental stage. Because coypu breed throughout the year, the study period cannot be assigned to a discrete reproductive phase of the annual cycle. Animals were not permanently marked.

### GPS device and tag attachment protocol

We used glue-on GPS tags (TechnoSmart, Rome, Italy; Axy-Trek 4G model), measuring approximately 40 × 20 × 10 mm and weighing ∼20 g (Figure 1c). Tags were equipped with a GPS unit and a solar panel to extend battery life. GPS locations were scheduled every 30 min and data were transmitted via the 4G network every 6 hours to achieve a compromise between temporal resolution, battery life and data transmission requirements for this exploratory deployment. GPS positional accuracy was approximately 30 m for single-fix acquisition under suitable reception conditions.

Data were retrieved through a dedicated online platform. All GPS units were tested under controlled conditions at the laboratory field site to ensure proper functioning, including successful acquisition of GPS signals and data transmission to the dedicated online platform.

Prior to deployment, each tag was enclosed within a protective synthetic mesh (∼20 × 20 mm mesh size, Ø 1.3 mm) that was hand-stitched around the device. Tags were glued directly onto the fur and attached to the lower back of the animal, approximately 5-10 cm from the base of the tail (Figure 1d). We used a two-component methacrylate adhesive (Araldite Methacrylate 2051), following glue-on approaches previously developed for semi-aquatic mammals. The mesh acted as an anchoring layer, reinforcing attachment while helping to reduce contact between the adhesive and the skin (Figure 1e). During attachment, adhesive (typically 25-50 mL per individual) was applied to the guard hairs surrounding the tag, ensuring strong fixation while avoiding contact with the skin. Particular attention was paid to maximizing adhesion while limiting movement of the device during curing. The device was attached to the fur rather than directly to the skin to avoid potential skin irritation or damage from the adhesive. After placement, the adhesive was allowed to cure (approximately 15 minutes under typical Mediterranean field conditions). The attachment was intended to allow natural detachment after several weeks. Note that even under the conservative assumption that the full 50 mL of adhesive remained on the animal, the combined mass of the GPS unit and adhesive would represent less than 3% of body mass for all tagged individuals. The protocol was first applied on two individuals during a preliminary trial conducted in 2024.

Besides Figure 1, additional videos illustrating key steps of the protocol are available online (see supplementary material at https://sdrive.cnrs.fr/s/GgqsCw3jk2Tnq6H).

## Results

The protocol was deployed on a total of N = 15 individuals (9 males, 6 females). Detailed outcomes for all 15 deployments are provided in Table 1, including monitoring duration. Deployment was successful in nine cases, yielding substantial GPS data for five individuals and more limited data for four, with data acquisition durations ranging from 7 to 27 days, reflecting variation in tag retention and/or device performance. In other cases, early tag loss or data transmission failure occurred. Data losses mainly resulted from missed GPS fixes, transmission failures, or early tag loss (Table 1).

**Table 1.** Performance and outcome of the 15 GPS tags deployed on coypus (Myocastor coypus) between October 2025 and March 2026 in southern France. Transmission duration corresponds to the interval between the first and last communication received from the device. Effective monitoring duration corresponds to the interval between the first and last GPS location obtained after release. Monitoring ended either because of tag detachment, transmission failure, abnormal device performance, animal mortality, or loss of contact with the tag.

| Tag ID | Transmission duration (days)* | Effective GPS monitoring duration (days)<sup>**</sup> | Number of GPS locations | Battery voltage at last transmission (mV) | Reason for end of monitoring | Sex | Body mass (g) | Tail length - Total length (cm) |
|---|---|---|---|---|---|---|---|---|
| 1 | 8.7 | 3.8 | 4 | 3794 | Early tag loss or transmission failure | F | 5300 | 39,5 - 55 |
| 2 | 26.7 | 21.8 | 11 | 3787 | Tag detachment or loss of signal | M | 6600 | 41 - 52 |
| 3 | - | - | - | - | No transmission received | M | 2850 | 28 - 41 |
| 4 | 14.7 | - | - | 3876 | Transmission only, no GPS fixes | F | 2450 | 31 - 38 |
| 5 | 10.0 | 2.4 | 7 | 3905 | Early tag loss or transmission failure | M | 7900 | 42 - 57 |
| 6 | 23.5 | 5.6 | 234<sup>†</sup> | 3797 | Animal found dead; cause of death undetermined | F | 5400 | 36,5 - 53 |
| 7 | 5.7 | 5.0 | 99 | 3896 | Early tag loss or transmission failure | F | 2500 | 27 - 38 |
| 8 | 27 | 0.1 | 3 | 3882 | Abnormal GPS performance | M | 6000 | 39 - 56 |
| 9 | <0.01 | - | - | 4123 | Immediate device failure | F | 6000 | 39,5 - 54 |
| 10 | 11.0 | 10.2 | 51 | 3803 | Tag detachment or loss of signal | F | 4450 | 37 - 50 |
| 11 | 30.7 | 0.02 | 2<sup>‡</sup> | 3794 | Test locations recorded during handling only | M | 3850 | 40 - 48 |
| 12 | 17.3 | 13.2 | 8 | 3796 | Tag detachment or loss of signal | M | 4900 | 40 - 48 |
| 13 | 72.7 | 22.7 | 762 | 3903 | Tag detachment or loss of signal | M | 7000 | 43,5 - 56,5 |
| 14 | 12.6 | 10.6 | 141<sup>§</sup> | 3971 | Tag detachment or loss of signal | M | 5400 | 47 - 43 |
| 15 | 19.7 | 10.7 | 107 | 3790 | Tag detachment or loss of signal | M | 4400 | 39 - 49 |

\* Time elapsed between deployment and the last transmission received from the device.
\*\* Time elapsed between the first and last valid GPS locations obtained.
<sup>†</sup> Includes locations transmitted after the death of the animal.
<sup>‡</sup> Locations recorded during handling prior to release.
<sup>§</sup> Dataset retained for technical evaluation despite anomalous timestamps.

For one representative individual (a male, tag ID 13 in Table 1) for which high-quality data were obtained, weighing 7 kg and measuring 565 mm in head–body length and 435 mm in tail length, the GPS tag remained functional for 22 days following capture in Candillargues. The resulting dataset provides a detailed account of movement trajectories over time (Figure 2a). Recorded locations allowed reconstruction of movement paths and identification of areas of repeated use. A more detailed analysis of inter-individual variability will be presented elsewhere.

**Figure 2.**
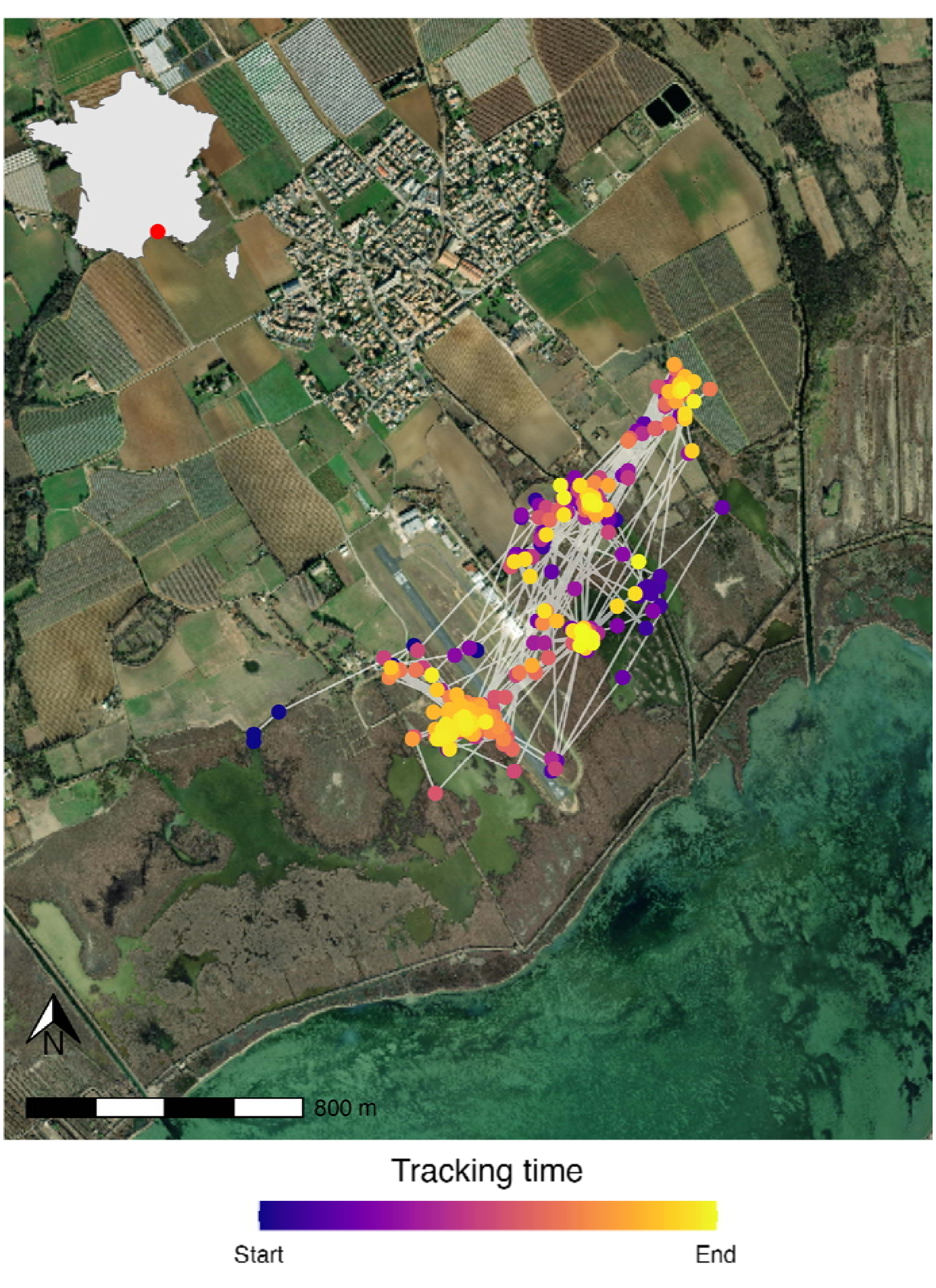
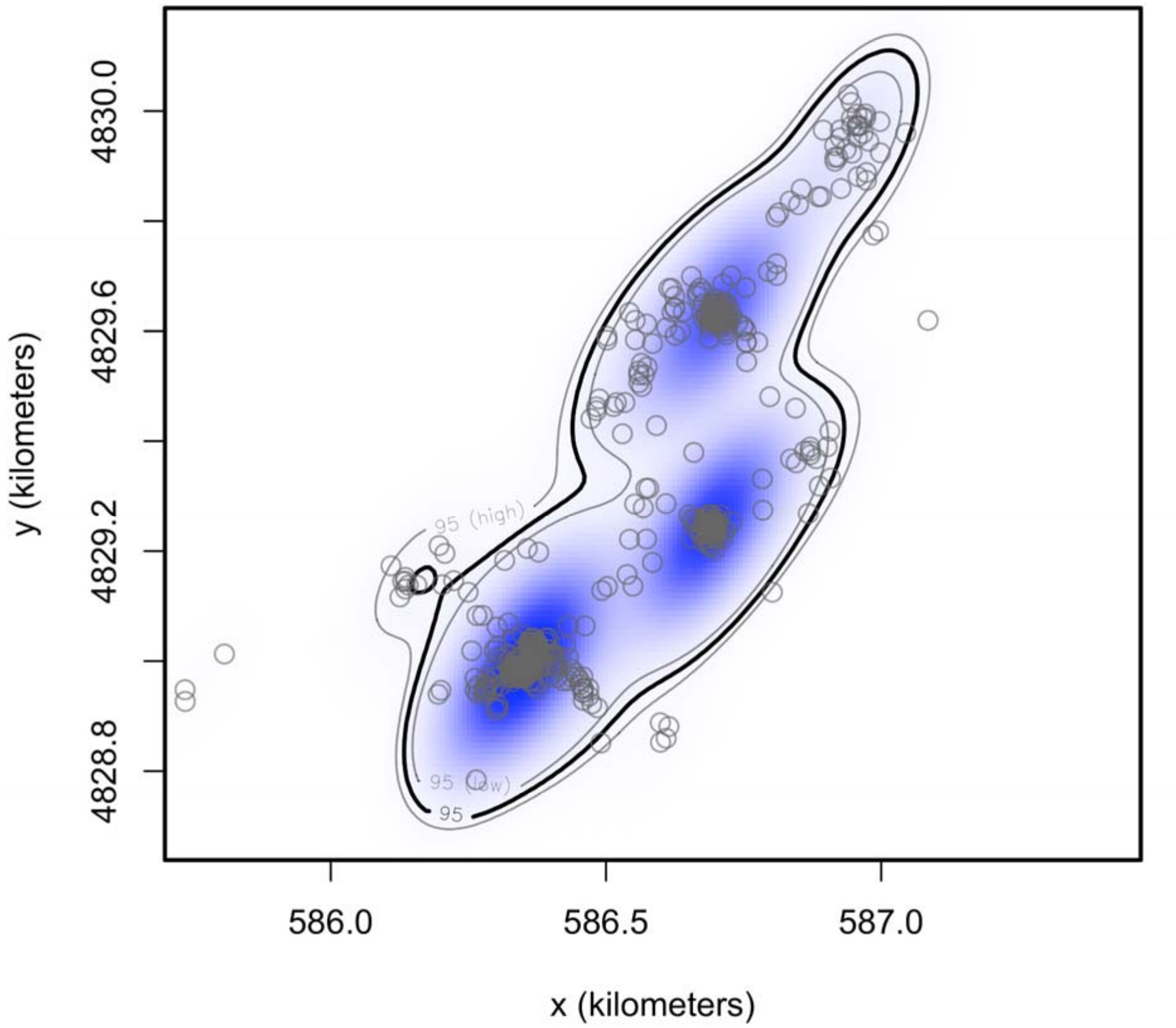
Spatio-temporal movement and home-range estimation of a GPS-tracked coypu (*Myocastor coypus*) in southern France. **(a)** Observed locations overlaid on a high-resolution satellite basemap (Esri World Imagery). Points are coloured according to tracking time, from the beginning (dark purple) to the end (yellow) of the monitoring period (February 1 to February 22, 2026), and connected by segments to illustrate movement paths. An inset map indicates the study area location in southern France. **(b)** Autocorrelated kernel density estimation (AKDE) of the utilization distribution derived from the same tracking data. The shaded surface represents space-use intensity, with darker areas indicating higher use, and contours delineate the 95% home range. Grey points show observed locations.

The corresponding utilization distribution, estimated using the R package ctmm and the autocorrelated kernel density estimation method (Calabrese et al. 2016) , indicates a home range of 52.2 ha (95% CI: 43.9-61.1 ha; Figure 2b). The estimated distribution reveals a spatially structured pattern of space use, with several core areas of high intensity embedded within a broader home range.

## Discussion

This study documents an exploratory application of a glue-on GPS tagging protocol to coypu, adapted from methods previously developed for semi-aquatic mammals such as beavers (e.g. Robstad et al. 2021, Pitman & Bastille-Rousseau 2023). More broadly, previous studies across a range of mammals show that adhesive attachment can be effective, but that its performance is highly species-specific and depends on factors such as morphology, pelage, behaviour and habitat use. In North American beavers (*C. canadensis*), Pitman & Bastille-Rousseau (2023) reported attachment durations of up to 56 days and average GPS fix success rates exceeding 50% for their best-performing attachment strategy. In contrast, our deployments produced more variable outcomes, ranging from complete transmission failures to successful deployments yielding several weeks of monitoring and hundreds of GPS locations. Because individuals were not recaptured and tags were not systematically recovered, exact retention times could not be estimated in our study. Instead, we quantified tag performance using transmission duration, effective monitoring duration, and the number of valid GPS locations obtained for each individual.

This variability likely reflects species-specific constraints. Previous applications of adhesive telemetry devices indicate that attachment performance can be strongly influenced by exposure to water, grooming, fur characteristics and mechanical abrasion (e.g. Carter et al. 2009; Oksanen et al. 2015; Cornelsen et al. 2022). These factors are all potentially important in coypu. Similarly to beavers, coypu experience repeated immersion, which may weaken adhesive bonds and affect GPS performance. However, coypu differ from beavers in several important respects. In particular, they frequently use narrow burrows excavated into riverbanks, where attached devices may be exposed to repeated friction and abrasion. Coypu are also smaller than beavers, implying a proportionally larger tag burden and potentially greater effects of body movements or grooming on attachment stability.

We did not conduct systematic behavioural observations after release and therefore cannot exclude behavioural or welfare effects of the device. Its size and dorsal position may have interfered with movements through narrow burrows or induced additional grooming or attempts to remove the tag. Because animals were not recaptured, we could not assess possible skin irritation, local injury, or other physical effects associated with the adhesive or tag detachment. These potential effects were not quantified and should therefore be considered in future applications of the protocol.

Seasonal variation in behaviour may also influence performance. In semi-aquatic mammals, increased time spent in burrows and higher grooming activity during certain periods can reduce both tag retention and fix success rates (e.g., Pitman & Bastille-Rousseau 2023). Another potential source of variation is molt. Because pelage condition and molt stage were not recorded at capture, we cannot determine whether coat replacement contributed to device loss. Similarly, age and reproductive status were not assessed directly, so we could not evaluate whether growth, age-related differences in pelage, pregnancy or lactation affected attachment performance. Telemetry performance may also vary with other individual characteristics, such as sex and body mass, as well as with environmental conditions affecting GPS reception, including vegetation cover, terrain and time spent in burrows. GPS performance was not assessed separately underwater or underground, although reduced satellite reception during immersion or while animals were inside burrows likely contributed to missed fixes. These effects could not be evaluated formally in this exploratory study. Future applications should therefore document pelage condition, molt stage and, where possible, age and reproductive status at deployment, together with relevant individual and environmental covariates.

Overall, our results reinforce a general conclusion emerging from previous adhesive-tagging studies: successful attachment protocols cannot necessarily be transferred directly among species, even when the species share broadly similar ecologies.

Telemetry studies on coypu remain relatively scarce, and existing approaches highlight the trade-offs inherent to tracking this semi-aquatic species. These trade-offs concern both the tracking technology and the method used to attach devices to animals. Haramis & White (2011) developed a beaded collar-based GPS/VHF system that achieved successful GPS tracks for 29 of 33 deployments (88%), with most collars remaining in place for approximately one month and one individual tracked for up to five months. However, despite extensive refinement of the collar design, foot entanglement remained a source of injury risk, occurring in 6% of deployments. Thus, collars should not be considered unsuitable for coypu, but their use involves a documented welfare trade-off that needs to be considered when choosing an attachment method. Regarding tracking technology, Banjade et al. (2023) used neck-mounted VHF transmitters to investigate home-range size and activity patterns of 24 coypu in South Korea. In their study, VHF tracking allowed monitoring over extended periods and yielded valuable ecological information, but required repeated field relocations and provided less frequent location data than automatically recorded GPS telemetry. Surgically implanted transmitters may avoid external attachment problems but require anesthesia and an invasive procedure, increasing handling complexity and making them less attractive when the primary objective is non-invasive attachment.

GPS and VHF tracking technologies can each be combined with different attachment methods, and their respective advantages should therefore be considered separately. GPS devices allow automatic recording of locations without repeated field relocations, whereas adhesive attachment avoids collar-related entanglement risks and surgical implantation. The main limitation of our protocol is the shorter and more variable duration of effective monitoring.

Consequently, rather than replacing existing telemetry approaches, glue-on GPS tags should be viewed as a complementary tool, particularly suited to studies requiring short-term, automatically recorded movement data while avoiding collars and invasive attachment procedures.

More broadly, our results emphasise the importance of a question-driven and pragmatic use of GPS telemetry, where feasibility and expected data yield are carefully evaluated prior to large-scale deployment (Latham et al. 2015). In this context, exploratory trials such as ours represent a necessary step in protocol development. Because this was an exploratory field trial, alternative adhesives, casing materials and attachment positions were not formally compared. The present study should therefore be viewed as an initial methodological proof of concept that identifies the main components requiring further optimisation, rather than as a full assessment of coypu home-range structure or population-level spatial organisation. Importantly, the aim of this contribution is not to evaluate coypu movement ecology, but to share practical methodological insights, including failures, that are rarely reported but are critical when developing new field protocols. Accordingly, the 30-min sampling interval and variable fix success obtained in some individuals would not support all forms of space-use analysis, particularly those requiring large numbers of locations. Furthermore, the positional accuracy of approximately 30 m limits the investigation of fine-scale movements, particularly in relatively small home ranges. Future applications should consider devices with greater positional accuracy and shorter sampling intervals, where compatible with battery life and study objectives. Transparent reporting of such limitations can help avoid unrealistic expectations and guide future improvements (Holton et al. 2021, Payne et al. 2026).

Based on our experience, we recommend: (i) pilot testing on a limited number of individuals, possibly in captive conditions; (ii) careful optimisation of tag placement, including comparison of the lower-back position used here with alternative locations such as the interscapular region, as well as optimisation of attachment materials and the minimum amount of adhesive required for secure attachment, including comparison with alternative adhesives such as flexible medical-grade products; (iii) careful consideration of the trade-off between device size, battery life and GPS performance, with smaller units potentially being preferable when shorter deployment periods or lower sampling frequencies are sufficient; (iv) explicit consideration of species-specific behaviours such as burrowing, immersion, and seasonal variation in activity; (v) post-tagging behavioural monitoring and, where feasible, recapture to assess potential adverse effects on animal welfare; and (vi) conservative expectations regarding deployment duration and data yield.

Our study provides a proof of concept for glue-on GPS tagging without anaesthesia in coypu. Although the protocol requires further optimisation, it represents a promising tool for studying coypu movements. Although performance was more variable than that reported in comparable studies on beavers, the protocol offers major practical advantages, including rapid deployment, limited handling time, and the absence of chemical immobilisation. By providing a transparent account of both successes and limitations, this study aims to support future applications of telemetry in semi-aquatic invasive rodents.

## Data availability

Code and data are available at https://github.com/oliviergimenez/coypu-gps-tagging-protocol.

## Acknowledgments

We thank Shinichi Watanabe for discussions on his experience with GPS tracking of coypu in Japan. We thank Mariline Poupaud for her support throughout the project and for encouraging us to initiate the GPS tracking work. We also thank our colleagues from Direction départementale des territoires et de la mer (DDTM34) for promptly issuing capture and release permits, and David Gomis for initiating the Observatoire Montpelliérain en Écologie et Évolution de la Santé, which enabled the collaboration behind this work. We are deeply grateful to all those who assisted with fieldwork, especially the trappers without whom this project would not have been possible, in particular Eric Deneuve, who was the first to place his trust in us, as well as Guilhem Guiraudou and Frédéric Gasque, and Gwenaëlle Faucon for her continuous support through the Maison de la Nature at Lattes.

## Ethics declarations

### Ethical approval

All procedures adhered to national and European regulations governing the care and use of animals (Directive 2010/63/EU; French authority Decision 2007/04/06; French Penal Code, Articles 521–1 and R. 654–1). All trapping procedures complied with French regulations (Decrees of the French Ministry of Ecology and Sustainable Development of 29 January 2007, pursuant to Article L. 427–8, and of 2 September 2016, pursuant to Article R. 427–6 of the French Environmental Code). Capture and release were authorised by the Direction départementale des territoires et de la mer (DDTM34; Prefectural orders No. DDTM34-2024-10-15318 and No. DDTM34-2025-07-16063). The intervention was limited to the external attachment of GPS tags and did not involve experimental procedures as defined under French regulations on the use of animals for scientific purposes. Consequently, no formal project authorisation (Demande d’Autorisation de Projet, DAP) was required. All handling and tagging operations were conducted by trained personnel who had received the required training and authorisation for handling live wild animals under French regulations. The project was reviewed by the local Animal Welfare Structure (Structure chargée du Bien-Être Animal) of the Centre d’Écologie Fonctionnelle et Évolutive.

